# Cryo-electron tomography reveals distinct binding geometries of axonemal dynein MTBDs on the native DMT B-tubule

**DOI:** 10.64898/2026.11.30.770160

**Authors:** Hiroshi Yamaguchi, Masahide Kikkawa

## Abstract

Axonemal dyneins drive ciliary and flagellar motility by generating forces through interactions with the B-tubules of neighboring doublet microtubules (DMTs). Although eight distinct types of axonemal dyneins play specialized roles in regulating ciliary beating, how their different microtubule-binding domains (MTBDs) interact with the B-tubule surface remains poorly understood. Structural characterization of these interactions within the native axoneme has been challenging because sliding between DMTs leads to variations in MTBD positions and conformations, causing their densities to become blurred and averaged out during structural analysis. Here, we performed large-scale cryo-electron tomography (cryo-ET) of zebrafish sperm axonemes and identified subsets of particles with well-resolved MTBD densities. These particles enabled us to visualize MTBDs from different axonemal dyneins bound at distinct positions on the native B-tubule surface. The B-tubule surface also showed weak densities near the MTBD-binding sites that may correspond to the intrinsically disordered C-terminal tails (CTTs) of tubulins. These results demonstrate the direct structural evidence for the diversity of MTBD-binding geometries on the B-tubule and reveal previously unresolved features of the dynein–microtubule interface. Our study provides a structural basis for further investigation into how differences in MTBD binding contribute to the specialized functions of individual axonemal dyneins.

## Introduction

Motile cilia and flagella generate coordinated bending motions which are essential for various physiological processes, including extracellular fluid transport, sperm motility, and embryonic development. Their core cytoskeleton, the axoneme, typically consists of nine peripheral doublet microtubules (DMTs) surrounding the central pair microtubules (9+2 structure). Axonemal motility is driven by axonemal dyneins, which are arrayed along DMTs to organize two distinct projections: outer-arm dyneins (OADs) and inner-arm dyneins (IADs). The OAD row consists of single large dynein molecules arranged at 24-nm intervals. The IAD row consists of seven types of IADs (IAD a-g) organized within 96-nm repeats (Oda et al., 2014). These dyneins generate ATP-dependent sliding forces through interactions with the B-tubule of adjacent DMTs, which are converted into bending movements by mechanical constraints within the axoneme. Although the structural organization and functional diversity of axonemal dyneins have been extensively characterized, how individual dyneins interact with the neighboring B-tubule remains poorly understood.

Axonemal dyneins interact with the neighboring B-tubule through their microtubule-binding domains (MTBDs) located at the tips of coiled-coil stalks extending from their motor domains. Structural studies of dyneins have established that MTBDs bind to the intradimer interface between α- and β-tubulin (Mizuno et al., 2004; Redwine et al., 2012; Lacey et al., 2019). Their microtubule-binding affinity is regulated by changes in the relative arrangement of the two helices forming the coiled-coil stalk (Carter et al., 2008; Kon et al., 2009; Redwine et al., 2012). NMR studies of cytoplasmic dynein MTBDs in distinct affinity states, together with cryo-EM analysis, have provided further insights into the structural basis of affinity switching during the dynein mechanochemical cycle (Takarada et al., 2014; Nishida et al., 2020). Although dynein MTBDs share a conserved architecture of six helices (H1–H6), they also exhibit structural variations, particularly in the flap region between H2 and H3 (Kato et al., 2014; Lacey et al., 2019; Rao et al., 2021; Ko et al., 2023). These variations may contribute to differences in how individual dyneins interact with the microtubule surface.

In addition to interacting with the tubulin lattice, dynein MTBDs may also interact with the intrinsically disordered, negatively charged C-terminal tails (CTTs) of α- and β-tubulin (Lacey et al., 2019; Rao et al., 2021). Tubulin CTTs undergo various post-translational modifications (PTMs), including polyglycylation and polyglutamylation, which can alter their molecular properties and interactions with the MTBDs (Janke, 2014; Kubo et al., 2010; Gadadhar et al., 2021; Kubo et al., 2024). A recent study has demonstrated that CTT modifications are distributed nonuniformly across the B-tubule, with polyglutamylation enriched on protofilament B9 (Alvarez Viar et al., 2024). These findings suggest that protofilament-specific tubulin modifications can provide distinct molecular environments for different axonemal dynein MTBDs.

Previous structural studies have provided important insights into how axonemal dynein MTBDs interact with microtubules. Cryo-electron microscopy (cryo-EM) analysis of the DNAH7 MTBD bound to an in vitro polymerized microtubule revealed that its extended flap contacts the adjacent protofilament and suggested an additional interaction involving a tubulin CTT (Lacey et al., 2019). Structural analysis of purified Tetrahymena OAD complexes reconstituted onto DMTs further revealed distinct microtubule-binding interfaces involving the MTBD flap or the associated light chain LC1 (Rao et al., 2021). These studies demonstrated that axonemal dynein MTBDs can interact with neighboring protofilaments through structural elements beyond their conserved microtubule-binding cores. However, in vitro polymerized microtubules differ from native axonemal B-tubules in their lattice organization, associated proteins, and PTMs. Moreover, the spatial arrangement of individual dyneins within the axoneme constrains the positions at which their MTBDs can bind, which is not fully reproduced in the dynein complexes reconstituted onto DMTs.

Recent advances in cryo-electron tomography (cryo-ET) and subtomogram averaging have enabled detailed structural analyses of axonemal dyneins within their native environment (Nicastro et al., 2006; Lin et al., 2014; Lin & Nicastro, 2018). However, MTBDs remain difficult to resolve because of their structural flexibility and positional heterogeneity. Unlike dynein tails, which are anchored to the A-tubule, MTBDs are connected to the motor domains through flexible coiled-coil stalks and undergo repeated cycles of attachment to and detachment from the neighboring B-tubule. Furthermore, relative sliding between DMTs can shift MTBD positions, causing their densities to become blurred during subtomogram averaging. Although single-particle cryo-EM has enabled high-resolution structural analyses of dynein–microtubule interactions, these approaches generally require the isolated DMTs or reconstituted dynein–microtubule complexes, which can disrupt their native interDMT organization (Lacey et al., 2019; Walton et al., 2021; Rao et al., 2021). These limitations have restricted direct comparisons of the binding geometries of different axonemal dynein MTBDs on the native B-tubule surface.

Here, we investigated the native B-tubule surface using large-scale cryo-ET analysis of zebrafish sperm axoneme, focusing on the interactions between axonemal dynein MTBDs and the microtubule lattice. By identifying subsets of particles with well-resolved MTBD densities, we visualized MTBDs from different axonemal dyneins bound at distinct positions on the B-tubule surface. We also observed scattered weak densities near the MTBD-binding sites that may correspond to the intrinsically disordered tubulin CTTs. These observations reveal detailed structural information on the native dynein–microtubule interface and provide a basis for further investigating the relationship between MTBD binding positions, tubulin surface organization, and the specialized functions of axonemal dyneins.

## Results

### Axonemal dynein MTBDs bind to distinct B-tubule protofilaments

To investigate the structures of axonemal dynein MTBDs bound to the native B-tubule, we focused on DMT5 and DMT6 among the nine axonemal DMTs, since these two DMTs are connected by a specialized linker called the 5–6 bridge (Lin et al., 2012; Chen et al., 2023). Axonemal dyneins anchored to DMT5 extend their stalks toward the DMT6 B-tubule, where their MTBDs interact with the microtubule. However, the 5–6 bridge restricts relative sliding between these two DMTs, unlike other adjacent DMT pairs. This structural constraint potentially reduces the positional variability of MTBDs attached to DMT6 and facilitates their structural characterization by subtomogram averaging.

To identify DMT5 and DMT6 in the axoneme, we utilized their positions relative to the central pair microtubules and their structural linkage via the 5–6 bridge. In the metazoan axoneme, DMT1 is defined as the DMT located on the axis perpendicular to the plane of the central pair microtubules, and its opposite is the 5–6 bridge. Furthermore, the 5–6 bridge maintains a relatively consistent spacing and angular relationship between DMT5 and DMT6 compared with other adjacent DMT pairs. Based on these structural features, we manually selected candidate DMT5 doublets from 3,087 tomograms of zebrafish sperm axoneme. Following particle classification and removal of classes containing debris, we obtained 19,739 DMT 96-nm repeats and 17,959 adjacent DMT 96-nm repeats for subtomogram averaging.

The resulting structure revealed the axonemal dynein stalks with their MTBDs attached to the adjacent DMT (Figs. 1 and S1). To assign these densities to individual axonemal dyneins, we examined the sectional slices of the averaged structures and traced the stalks extending from the dynein motor domains toward the adjacent B-tubule. We identified continuous stalk densities connecting the motor domains of OADβ, OADγ, IADfα, IADfβ, and IADa to their respective MTBDs on the adjacent DMT B-tubule (Fig. 1B–D, red arrows, and 1F). These dynein stalks extended toward distinct B-tubule positions: OADβ MTBD located between B6 and B7, OADγ between B7 and B8, IADfα and IADfβ between B8 and B9, and IADa between B9 and B10 (Fig. 1B–E). These observations demonstrate that axonemal dynein MTBDs bind to distinct B-tubule protofilaments of the adjacent DMT.

**Figure 1.**
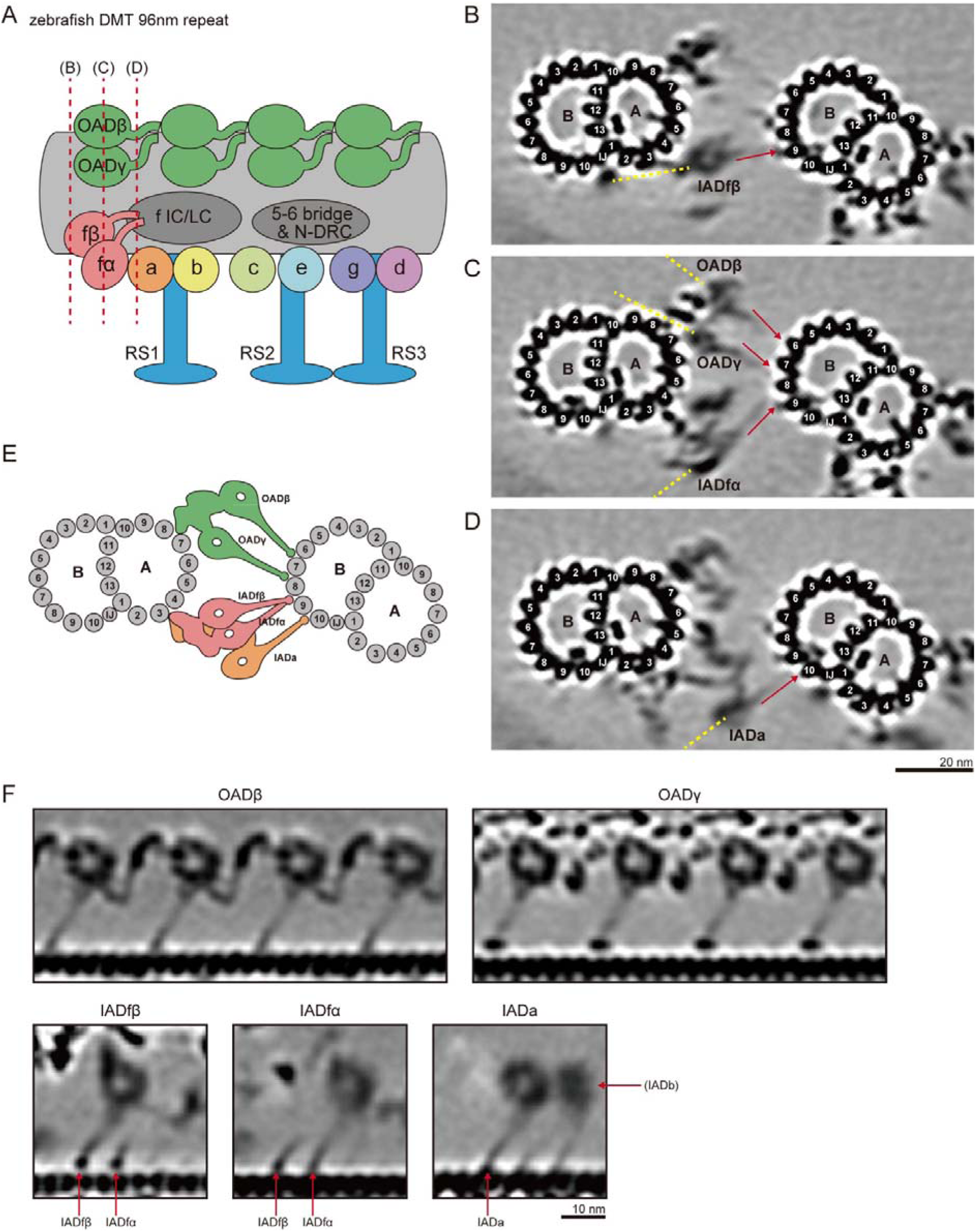
Axonemal dyneins extend their stalks toward distinct protofilaments of the adjacent B-tubule. (A) Schematic diagram of zebrafish DMT 96-nm repeat. The motor domains of axonemal dyneins are shown in green (OADβ and OADγ) or rainbow colors (IAD fβ, fα, a, b, c, e, g, and d). N-DRC, nexin-dynein regulatory complex; f IC/LC, IAD-f intermediate chain and light chain complex; RS, radial spoke. Red dotted lines indicate the slice positions shown in B–D. (B–D) Sectional slices showing the axonemal dynein stalks extending toward the distinct protofilaments of the adjacent B-tubule. A, A-tubule; B, B-tubule. Scale bar: 20 nm. (E) Schematic diagram of B–D. (F) Sectional slices of individual axonemal dyneins showing their stalk and MTBD domains. Slice positions are indicated by yellow dotted lines in B–D. Scale bar: 10 nm.

On the other hand, the structures of IADb, IADc, IADe, and IADg were not clearly resolved. Although the motor domain of IADb was identifiable, its stalk density appeared to be branched, suggesting conformational heterogeneity (Fig. 1F, adjacent to IADa). For IADc, IADe, and IADg, no clearly identifiable densities were observed. Given the proximity of their expected positions to the 5–6 bridge (Fig. 1A), the lack of these densities may reflect the specialized axonemal architecture associated with the bridge. For IADd, we identified the stalk density extending from its motor domain in the preceding 96-nm repeat, as described in the next section.

### B-tubule surface of the adjacent DMT shows the MTBD and tubulin CTT densities

To further analyze the interaction between axonemal dynein MTBDs and the B-tubule surface, we performed local refinement of the B-tubule of the adjacent DMT. (Fig. 2A–C). As identified in Fig. 1, the refined structure showed the MTBDs of OADβ, OADγ, IADfα, IADfβ, and IADa. In addition, we identified the IADd MTBD extending from the preceding 96-nm repeat. These six MTBDs bound to distinct sites on the B-tubule: OADβ to protofilament B6, OADγ to B7, IADfα and IADfβ to B8, and IADa and IADd to B9. The MTBDs of OADβ, OADγ, and IADfα bound to laterally adjacent tubulin dimers in different protofilaments, following the helical arrangement of the B-tubule lattice. The IADfα and IADfβ MTBDs were separated by approximately 8 nm, binding to adjacent tubulin dimers along the same protofilament B8. The IADa and IADd MTBDs bound to protofilament B9 at positions with one tubulin dimer outside from those of IADfα and IADfβ, respectively.

**Figure 2.**
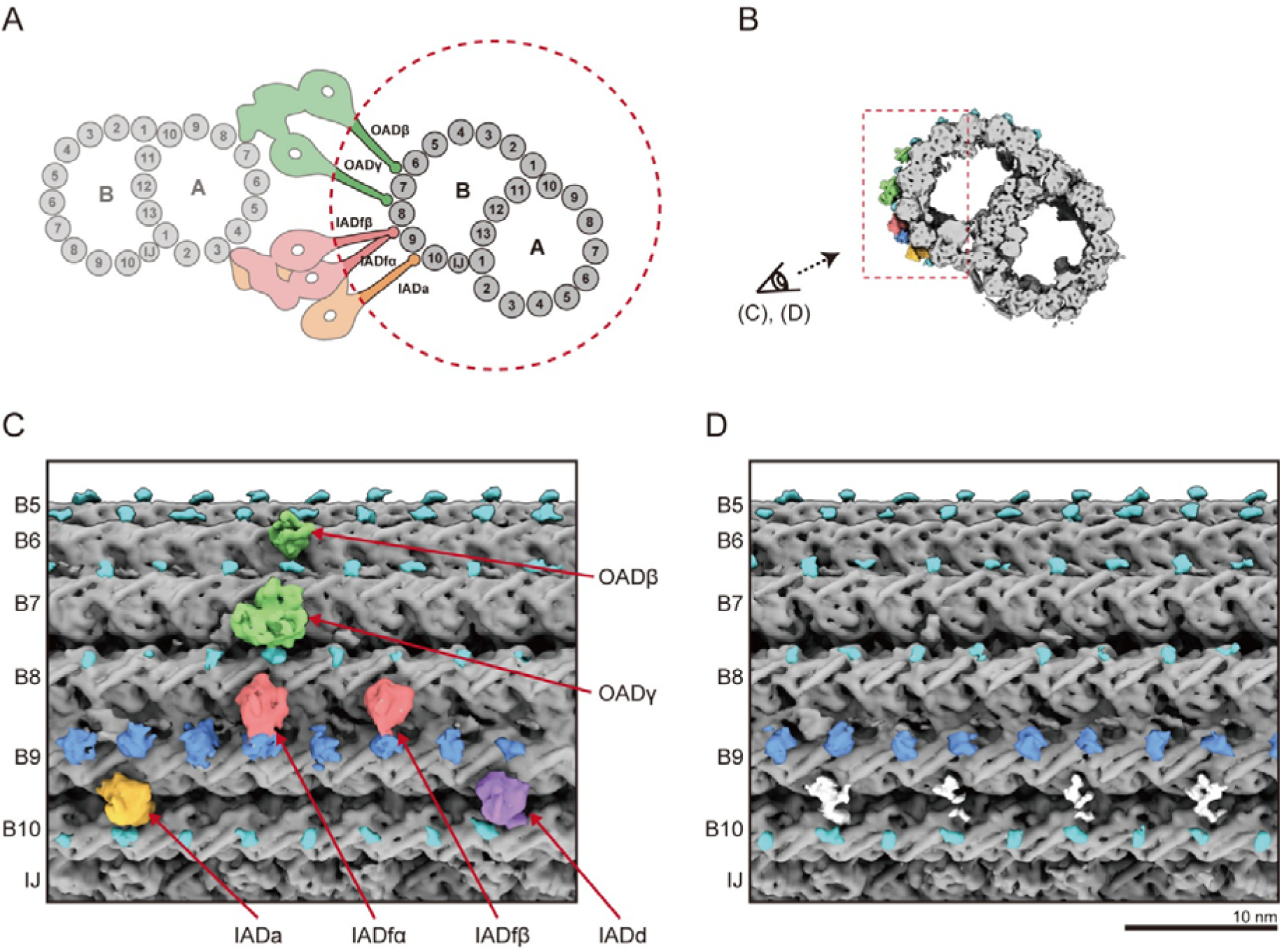
Axonemal dynein MTBDs bind to distinct positions on the B-tubule surface. (A) Schematic diagram of the DMT with the MTBDs of adjacent DMT’s axonemal dyneins bound to the B-tubule surface. (B) Observed region of B-tubule surface shown in C–D. The eye and arrow indicate the viewing direction. (C) Structure of B-tubule surface with well-resolved MTBD densities. The MTBDs of OADβ and OADγ are shown in green; IADfα and IADfβ in red; the IADa MTBD in orange; and the IADd MTBD in violet. In addition to the MTBDs, the B-tubule surface shows densities corresponding to tubulin CTTs colored in cyan (protofilament B5, B6, B7, B8, and B10) or blue (protofilament B9). (D) Structure of B-tubule surface without well-resolved MTBD densities. Blurred densities of IAD MTBDs are shown in white. Scale bar: 10 nm.

In contrast to the adjacent DMT, no clearly resolved MTBD densities were observed on the B-tubule of the dynein-anchoring DMT (Fig. 2D). This may reflect positional variability of MTBDs due to relative sliding between DMTs, which could cause the MTBD densities to become blurred during subtomogram averaging. However, weak densities were still observed between protofilaments B9 and B10 at approximately 8-nm intervals (Fig. 2D, white). Previous structural studies suggested that the MTBDs of the six single-headed IADs (IADa, b, c, e, g, d) bind near protofilaments B9 and B10 (Ghanaeian et al., 2023; Song et al., 2020), as we partly show with IADa and IADd. These weak densities may reflect the averaging of IAD MTBDs bound at different positions along B9.

In addition to the MTBD densities, the B-tubule surface exhibited scattered weak densities that may correspond to the intrinsically disordered CTT of tubulins (Fig. 2C–D, cyan and blue). Notably, these densities were not uniformly distributed across the B-tubule surface; markedly stronger densities were observed along protofilament B9 (Fig. 2C, blue). This distribution is consistent with previous reports of nonuniform tubulin post-translational modifications across the B-tubule, with preferential polyglutamylation of B9 (Alvarez Viar et al., 2024). On B-tubule surfaces without MTBDs, the same CTT density pattern was also observed (Fig. 2D), suggesting that their visibility did not depend on the presence of well-resolved MTBDs or stable DMT-DMT linkage. At all six identified MTBD-binding sites, CTT densities extending from adjacent protofilaments were positioned near the MTBD surfaces. These observations suggest that tubulin CTTs from neighboring protofilaments contribute to the interactions between MTBDs and the B-tubule.

### OADβ and OADγ MTBDs exhibit distinct spatial relationships with adjacent tubulin CTT densities

To characterize the structures of axonemal dynein MTBDs on the native B-tubule surface in more detail, we further classified the subtomogram particles of adjacent DMT B-tubules, focusing on the six individual MTBDs. We finally obtained improved MTBD structures with 10074 particles for OADβ, 7277 particles for OADγ, 7818 particles for IADfα, 7561 particles for IADfβ, 7603 particles for IADa, and 8588 particles for IADd (Fig. S2). The final resolutions of these structures, including the tubulin region, were approximately 6 Å, although the local resolution map of the MTBD regions exhibited approximately 8–10 Å resolution.

We first examined the structures of the OADβ and OADγ MTBDs (Fig. 3A–C). The OADγ MTBD was associated with an additional density corresponding to LC1, consistent with previous structural studies (Ichikawa et al., 2015; Toda et al., 2020; Rao et al., 2021). We performed rigid-body fitting of AlphaFold-predicted models of Dnah9 and Dnah8 into the OADβ and OADγ MTBD densities, respectively (Fig. 3D–E). The fitted models allowed us to identify the positions of the six MTBD helices (H1–H6) and the flap region between H2 and H3. Furthermore, the fitted LC1 model showed that LC1 interacts with the H5 helix and flap region of the OADγ MTBD, consistent with previous structural studies (Toda et al., 2020).

**Figure 3.**
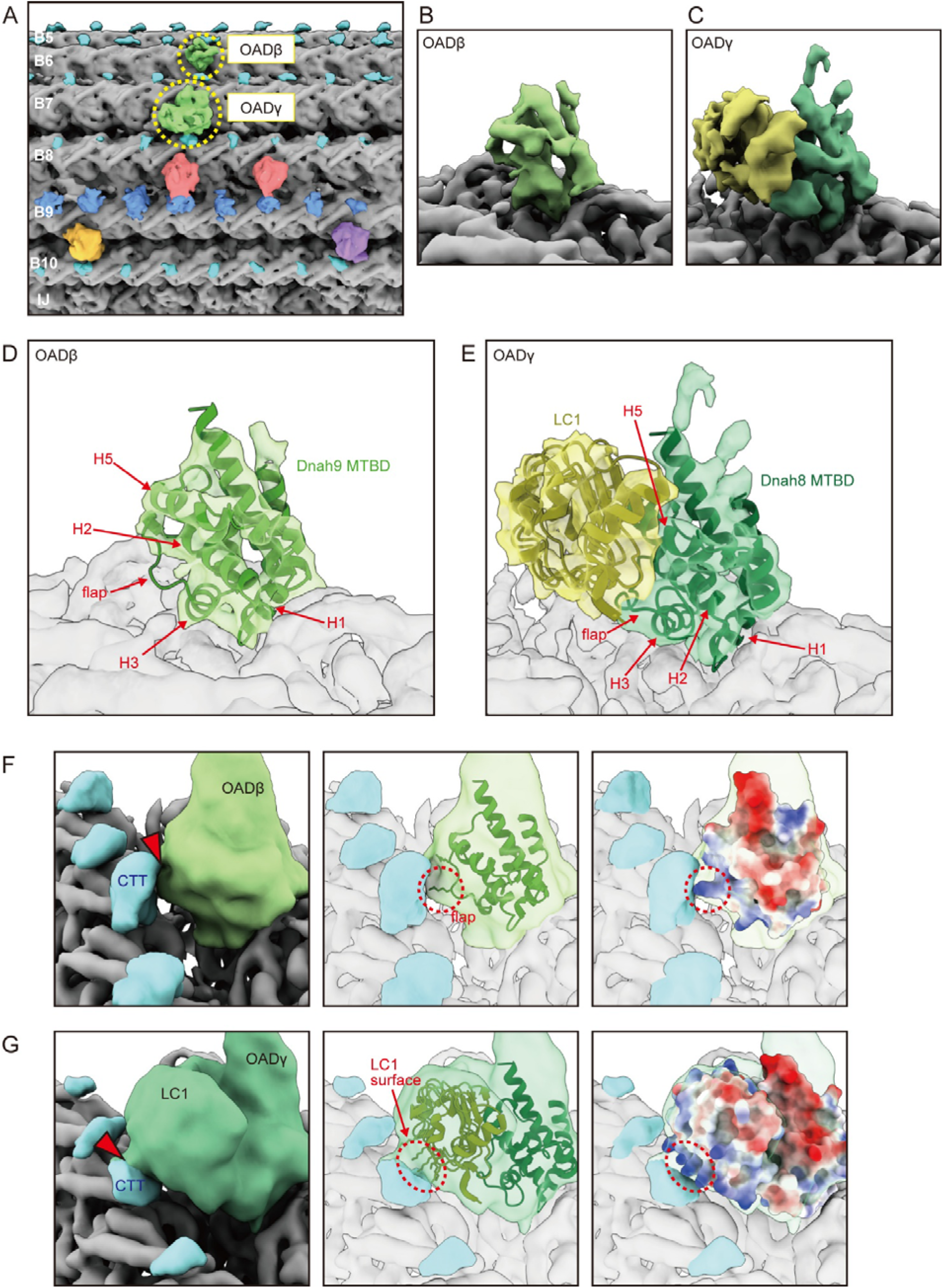
Detailed structures of OADβ and OADγ MTBDs bound to the native B-tubule surface. (A) Positions of the OADβ and OADγ MTBDs on the B-tubule surface. (B–C) Detailed structures of the OADβ and OADγ MTBDs. LC1 is bound to the OADγ MTBD and is shown in yellow. (D–E) AlphaFold-predicted models were rigid-body fitted into the MTBD densities: Dnah9 for OADβ and Dnah8 for OADγ. Of the six helices in the MTBD, the foreground visible helices are indicated (H1, H2, H3, and H5). The flap region is located between helices H2 and H3. (F–G) Contact sites between MTBD and tubulin CTT densities were visualized by applying a low-pass filter and lowering the isosurface rendering threshold. Red arrowheads in the left panels indicate the contact sites. The middle panels show the fitted MTBD models from D–E overlaid on the density maps. The right panels show the molecular surfaces colored according to their Coulombic potential overlaid on the density maps; blue indicates positive potential and red indicates negative potential. (F) Red dotted circles indicate amino acid side chains in the OADβ flap region that extend toward the contact site. The molecular surface of this region exhibits positive potential in the right panel. (G) Red dotted circles indicate amino acid side chains on the LC1 surface that extend toward the contact site. The molecular surface of this region exhibits positive potential in the right panel.

We also examined the spatial relationships between these MTBDs and the CTT densities observed on the B-tubule surface. By applying a low-pass filter and lowering the isosurface rendering threshold, we visualized CTT densities extending toward the surfaces of OADβ and OADγ MTBDs (Fig. 3F–G). In OADβ, the CTT density approached the flap region, where the fitted model showed amino acid side chains extending from this region toward the CTT density (Fig. 3F, middle panel, red dotted circle). Coulombic potential mapping revealed a positively charged surface at this putative contact site (Fig. 3F, right panel, red dotted circle). On the other hand, the CTT density near OADγ MTBD approached the surface of LC1 (Fig. 3G). The fitted LC1 model showed amino acid side chains extending toward this contact site, and the corresponding molecular surface exhibited positive Coulombic potential. These observations are consistent with previous structural studies suggesting that the OAD MTBD flap or the OADγ-associated LC1 can contribute to interactions with negatively charged tubulin CTTs (Rao et al., 2021).

### IADfα and IADfβ MTBDs exhibit H5-mediated contacts with the prominent CTT densities of B9

We next examined the structures of the IADfα and IADfβ MTBDs (Fig. 4A–C). Both MTBDs were bound to protofilament B8 and exhibited similar structural features. We performed rigid-body fitting of AlphaFold-predicted models of Dnah10 and Dnah2 into the IADfα and IADfβ MTBD densities, respectively (Fig. 4D–E). The fitted models allowed us to identify the positions of the six MTBD helices and the flap region between H2 and H3.

**Figure 4.**
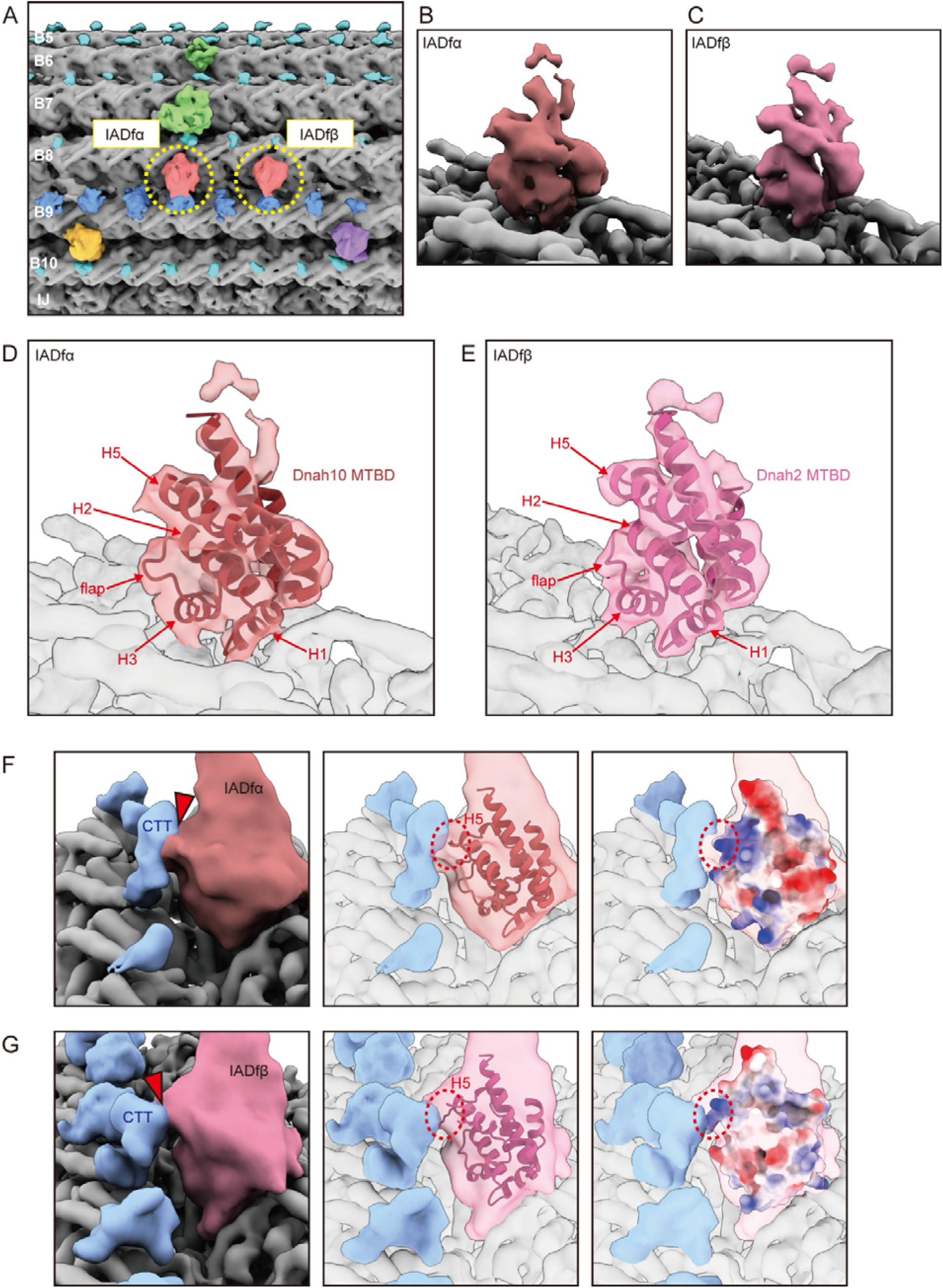
Detailed structures of IADfα and IADfβ MTBDs bound to the native B-tubule surface. (A) Positions of the IADfα and IADfβ MTBDs on the B-tubule surface. (B–C) Detailed structures of the IADfα and IADfβ MTBDs. (D–E) AlphaFold-predicted models were rigid-body fitted into the MTBD densities: Dnah10 for IADfα and Dnah2 for IADfβ. Of the six helices in the MTBD, the foreground visible helices are indicated (H1, H2, H3, and H5). The flap region is located between helices H2 and H3. (F–G) Contact sites between MTBD and tubulin CTT densities were visualized by applying a low-pass filter and lowering the isosurface rendering threshold. Red arrowheads in the left panels indicate the contact sites. The middle panels show the fitted MTBD models from D–E overlaid on the density maps. The right panels show the molecular surfaces colored according to their Coulombic potential overlaid on the density maps; blue indicates positive potential and red indicates negative potential. (F) Red dotted circles indicate amino acid side chains in the IADfα H5 helix that extend toward the contact site. The molecular surface of this region exhibits positive potential in the right panel. (G) Red dotted circles indicate amino acid side chains in the IADfβ H5 helix that extend toward the contact site. The molecular surface of this region exhibits positive potential in the right panel.

IADfα and IADfβ MTBDs were characterized by the presence of B9’s prominent CTT densities adjacent to their surfaces. Applying a low-pass filter and lowering the isosurface rendering threshold allowed us to visualize the CTT densities extending toward the surfaces of IADfα and IADfβ MTBDs (Fig. 4F–G). Unlike OADβ MTBD, in which the CTT density approached its flap region, the CTT densities near IADfα and IADfβ approached their helix H5 (Fig. 4F–G, middle panels, red dotted circles), which is positioned farther from the microtubule surface than the flap. The fitted models showed amino acid side chains extending from H5 toward these putative contact sites. Coulombic potential mapping revealed positively charged surfaces at these sites, whereas the flap regions of the IADfα and IADfβ MTBDs lacked similarly pronounced positive potential. These observations suggest that IADfα and IADfβ MTBDs may interact with tubulin CTTs through helix H5 rather than the flap region.

### IADa and IADd MTBDs exhibit prominent flaps extending toward the adjacent protofilament B10

Last, we examined the structures of IADa and IADd MTBDs (Fig. 5A–C). Both MTBDs were bound to protofilament B9 and exhibited similar structural features. We performed rigid-body fitting of AlphaFold-predicted models of Dnah12 and Dnah1 into the IADa and IADd MTBD densities, respectively (Fig. 5D–E). The fitted models allowed us to identify the positions of the six MTBD helices and the flap region between H2 and H3.

**Figure 5.**
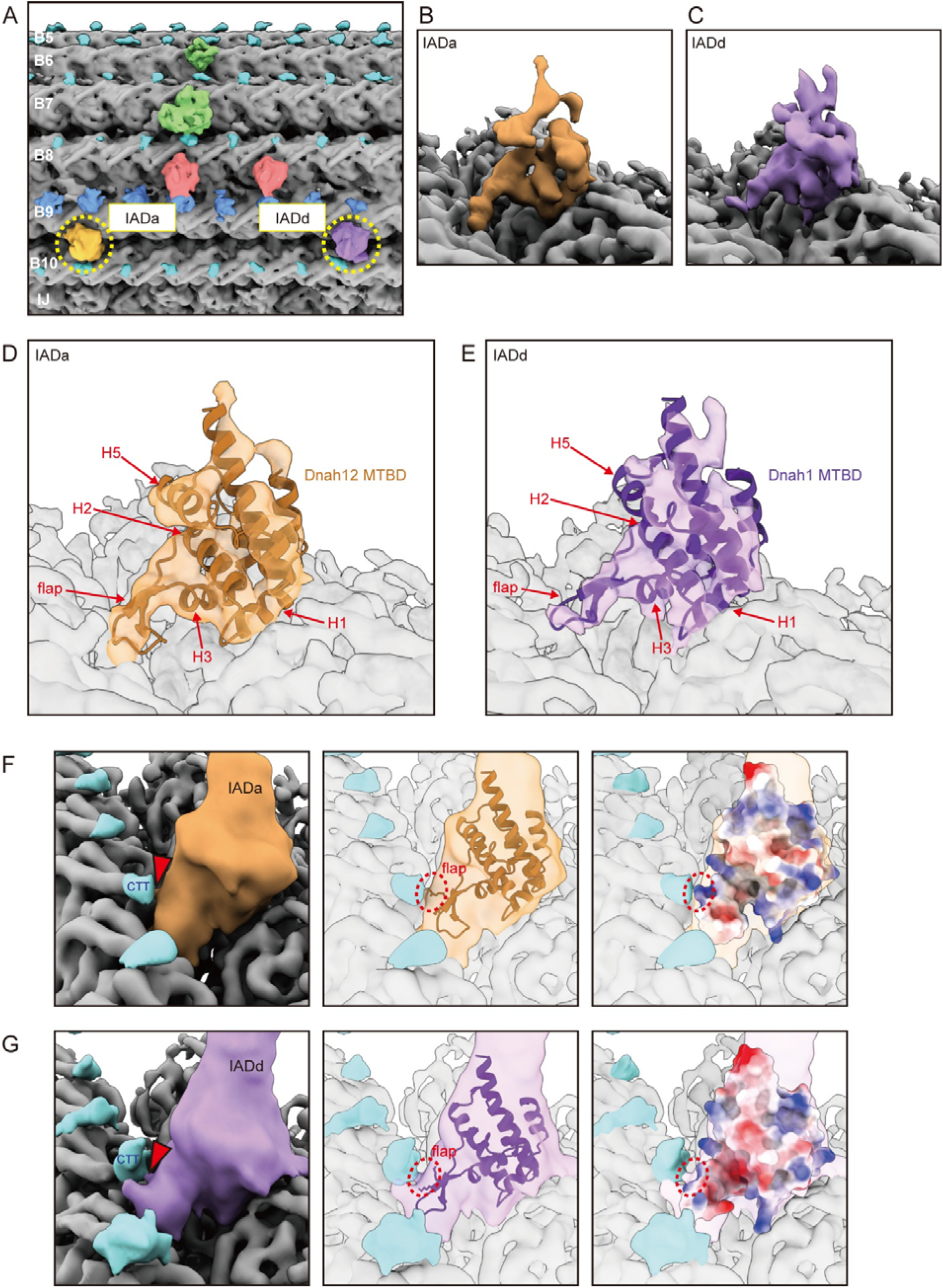
Detailed structures of IADa and IADd MTBDs bound to the native B-tubule surface. (A) Positions of the IADa and IADd MTBDs on the B-tubule surface. (B–C) Detailed structures of the IADa and IADd MTBDs. (D–E) AlphaFold-predicted models were rigid-body fitted into the MTBD densities: Dnah12 for IADa and Dnah1 for IADd. Of the six helices in the MTBD, the foreground visible helices are indicated (H1, H2, H3, and H5). The large flap region is located between helices H2 and H3 and extends toward the adjacent protofilament. (F–G) Contact sites between MTBD and tubulin CTT densities were visualized by applying a low-pass filter and lowering the isosurface rendering threshold. Red arrowheads in the left panels indicate the contact sites. The middle panels show the fitted MTBD models from D–E overlaid on the density maps. The right panels show the molecular surfaces colored according to their Coulombic potential overlaid on the density maps; blue indicates positive potential and red indicates negative potential. (F) Red dotted circles indicate amino acid side chains in the IADa flap region that extend toward the contact site. The molecular surface of this region exhibits positive potential in the right panel. (G) Red dotted circles indicate amino acid side chains in the IADd flap region that extend toward the contact site. The molecular surface of this region exhibits positive potential in the right panel.

IADa and IADd MTBDs were characterized by their prominent flap regions extending toward the adjacent protofilament B10. This structural feature is consistent with the previous study of DNAH7 MTBD, another member of the single-headed IAD heavy chains (Lacey et al., 2019). In DNAH7, the flap interacts with helix H10 of β-tubulin and the H6–H7 loop of α-tubulin in the adjacent protofilament. Similarly, the IADa and IADd flaps extended toward the intradimer interface between α- and β-tubulin of the adjacent protofilament. The DNAH7 study also reported the putative CTT density connecting the MTBD and the adjacent protofilament. To investigate whether similar features were present in IADa and IADd, we applied a low-pass filter and lowered the isosurface rendering threshold, revealing CTT densities extending toward the surfaces of IADa and IADd MTBDs (Fig. 5F–G). These densities approached the flap regions of the MTBDs (Fig. 5F–G, middle panels, red dotted circles). The fitted models showed amino acid side chains extending from the flaps toward these putative contact sites, and the Coulombic potential mapping revealed positively charged surfaces at the corresponding regions. These observations suggest that IADa and IADd MTBDs interact with the adjacent protofilament through two distinct interfaces: the extended flap directed toward the tubulin intradimer interface and the putative interaction with the tubulin CTT.

## Discussion

In this study, we characterized the binding geometries of six axonemal dynein MTBDs on the native B-tubule surface using large-scale cryo-electron tomography of zebrafish sperm axonemes. By focusing on DMT5 and DMT6, which are connected by the specialized 5–6 bridge, we obtained subtomogram averages with well-resolved MTBD densities and revealed that MTBDs of OADβ, OADγ, IADfα, IADfβ, IADa, and IADd bind to distinct positions across protofilaments B6–B9. In addition, we observed weak densities potentially corresponding to tubulin CTTs on the B-tubule surface, with different MTBDs exhibiting distinct spatial relationships to these densities. MTBD model fitting further suggested that the flap region, helix H5, or the OADγ-associated LC1 contributes to interactions with neighboring tubulin CTTs in different dyneins. These results provide a structural framework for understanding the diversity of dynein–microtubule interactions within the native axoneme, and suggest that individual axonemal dyneins employ distinct molecular interfaces to interact with the B-tubule.

The OAD MTBDs exhibited structural features consistent with a previous cryo-EM study of Tetrahymena OADs reconstituted onto isolated DMTs (Rao et al., 2021). Unlike the three-headed OADs of Tetrahymena, vertebrate OADs contain two heavy chains. Despite this difference, we observed similar structural features, including the LC1 association with the OADγ MTBD, CTT density approaching the OADβ flap, and CTT density approaching the LC1 surface. OADβ flap and LC1 interface exhibited positively charged molecular surfaces, consistent with potential electrostatic interactions with negatively charged tubulin CTTs. These findings suggest that the molecular features underlying OAD–microtubule interactions are conserved between Tetrahymena and vertebrates.

The IADa and IADd MTBDs also exhibited structural features consistent with a previous study. Cryo-EM analysis of DNAH7 bound to an in vitro polymerized microtubule revealed that its extended flap contacts the adjacent protofilament and suggested an additional interaction with a tubulin CTT (Lacey et al., 2019). Similarly, the extended flaps of IADa and IADd were directed toward the adjacent protofilament B10, while adjacent CTT densities approached the flap regions. These findings suggest that IADa and IADd MTBDs interact with the adjacent protofilament through two interfaces, flaps and tubulin CTTs, extending previously reported structural features for DNAH7 to other IAD MTBDs within the native axoneme.

The IADfα and IADfβ MTBDs exhibited distinctive spatial relationships with adjacent CTT densities. Detailed microtubule-bound structures of these MTBDs have not been reported previously. Both MTBDs bound to protofilament B8, adjacent to the prominent CTT densities extending from B9. Unlike OADβ, IADa, and IADd, whose flap regions were approached by CTT densities, the CTT densities near IADfα and IADfβ approached their helix H5. The positively charged H5 surfaces may interact electrostatically with negatively charged tubulin CTTs. Although H5 is positioned farther from the microtubule surface than the flap, we observed no clear contact between the flap and CTT densities, consistent with the absence of a pronounced positive electrostatic potential on the flap regions. H5–CTT interactions have been proposed for cytoplasmic dyneins based on molecular dynamics simulations (Tajielyato & Alexov, 2019). Our observations provide structural support for this putative H5–CTT interaction, suggesting that IADf MTBDs utilize an interaction mode distinct from the flap- or LC1-associated interfaces observed in other axonemal dyneins.

The protofilament B9 exhibited prominent CTT densities, which may correspond to preferential polyglutamylation of B9 tubulins. Previous studies proposed that the B9 protofilament contributes to electrostatic interactions between negatively charged tubulin CTTs and the positively charged interface of the nexin–dynein regulatory complex (N-DRC) (Kubo & Oda, 2017; Alvarez Viar et al., 2024). This interaction allows sliding between adjacent DMTs while maintaining their lateral connections. In this study, we observed prominent CTT densities extending from B9 toward helix H5 of the IADfα and IADfβ MTBDs, suggesting that B9 CTTs contribute not only to interactions with the N-DRC but also to the binding of IADfα and IADfβ MTBDs. The preferential polyglutamylation of B9 may provide a specialized electrostatic environment for both interdoublet connections and dynein–microtubule interactions within the axoneme.

Previous structural analysis of Tetrahymena OADs reported that individual heavy chains exhibit different stalk orientations relative to their MTBD-bound protofilaments (Rao et al., 2021). In our study, the stalk regions were not sufficiently resolved to compare their overall orientations in detail. However, the resolved MTBD densities still included the distal portions of stalk CC1 and CC2, allowing us to compare their local orientations by superimposing the MTBD-bound tubulin dimers (Fig. S3). Overall, the MTBD cores and stalk segments exhibited similar orientations, with no clear difference between OADβ and OADγ. This observation does not necessarily contradict the previous report, because our analysis was limited to the distal stalk segments rather than the overall stalks. Nevertheless, subtle differences were observed between IADfα and IADfβ and between IADa and IADd. These differences were more apparent in cross-sectional views for IADfα and IADfβ and in longitudinal views for IADa and IADd, particularly in the orientations of the CC2 segments (Fig. S3E–F, yellow lines). Notably, the stalks of IADfα and IADfβ extend toward the same protofilament B8, from markedly different directions in the cross-sectional plane (Fig. 1E). Their different CC2 orientations may reflect these distinct stalk trajectories, suggesting that the stalk orientations of IADs may also be influenced by the spatial organization of individual dynein complexes.

One limitation of this study is that we resolved the MTBD structures of only six axonemal dynein heavy chains, and our analysis focused on DMT5 and DMT6, where relative sliding is specifically restricted by the 5–6 bridge. Although this structural constraint facilitated the visualization of MTBDs, it remains unclear whether the observed binding geometries of MTBDs are conserved among other DMT pairs. Further structural analyses of the remaining MTBDs and other DMT pairs are needed to obtain a comprehensive understanding of dynein–microtubule interactions within the axoneme.

A second limitation concerns the nucleotide conditions under which the structures were obtained. During ciliary and flagellar beating, dynein MTBDs repeatedly bind to and detach from the B-tubule as dyneins undergo their ATP-dependent mechanochemical cycles, changing their binding positions along protofilaments. Moreover, previous cryo-ET analysis of Chlamydomonas axonemes suggested that the addition of ATP and vanadate (to stabilize the ADP·Vi state) induces a circumferential tilt of the IADfα head and stalk, potentially shifting its MTBD-binding site from the B8–B9 interface to the B9–B10 interface (Kubo et al., 2018). Thus, the MTBD arrangements and their spatial relationships with tubulin CTTs may vary depending on the mechanochemical states of individual dyneins. In this study, however, to reduce conformational heterogeneity in axonemal dyneins, we purified the zebrafish sperm axoneme and prepared the cryo-EM grid without adding ATP, resolving only apo-state MTBD geometries. Structural analyses under defined nucleotide conditions are needed to characterize the changes in the dynein–microtubule arrangement throughout the dynein mechanochemical cycle.

Finally, the limited resolution of the MTBD structures prevented detailed characterization of their molecular interactions. Although the tubulin regions reached a resolution of approximately 6 Å, the MTBD regions were resolved to approximately 8–10 Å, which was insufficient to construct reliable models for characterizing their interactions with neighboring molecules. Moreover, the putative CTT densities became apparent only after low-pass filtering and lowering the isosurface threshold. Therefore, although the spatial relationships between the MTBDs and the putative CTT densities suggest diverse modes of interaction, the molecular identity of these densities and the proposed interactions remain to be experimentally validated. Higher-resolution structural analyses, together with biochemical and functional studies, will be necessary to establish the molecular basis and functional significance of these potential interactions.

In conclusion, our study reveals distinct binding geometries of six axonemal dynein MTBDs on the native B-tubule and their diverse spatial relationships with putative tubulin CTT densities. Differences in protofilament-binding positions, potential CTT interfaces, and MTBD orientations suggest multiple strategies for engaging the microtubule lattice. By comparing these MTBDs within their native axonemal environment, our findings provide a structural framework for investigating how diverse dynein–microtubule interactions contribute to the specialized functions of individual axonemal dyneins.

## Materials and Methods

### Cryo-grid preparation of zebrafish sperm axoneme

Zebrafish spermatozoa were released from the dissected testis and collected in Hank’s buffer (137 mM NaCl, 5.4 mM KCl, 0.25 mM Na2HPO4, 0.44 mM KH2PO4, 1.3 mM CaCl2, 1.0 mM MgSO4, and 4.2 mM NaHCO3). For the purification of sperm axonemes, sperm heads and membranes were removed by adding 2% Nonidet P-40 to Hank’s buffer. Demembranated axonemes were collected by centrifugation (5000 g, 3 min), then resuspended in HMDEKAc buffer (30 mM HEPES at pH 7.2, 5 mM MgSO4, 1 mM dithiothreitol, 1 mM EGTA, and 50 mM CH3COOK). Purified sperm axonemes were diluted to desired concentrations in HMDEKAc buffer containing 0.01% Nonidet P-40. Methylated gold nanoparticles (1:10 final dilution of 5-fold concentrated stock; CGM2K-10-25, Cytodiagnostics) were added as fiducial markers. Holey carbon grids were glow-discharged to make them hydrophilic and then moisturized with a manual blot of 5 μl HMDEKAc buffer containing 0.01% Nonidet P-40 and 0.1 mg/ml BSA. 5 μl of sample solution was loaded onto the grid, and then the excess liquid was removed with filter paper to make a thin film of the solution. Immediately after, the grid was plunged into liquid ethane at −180 °C for a rapid freeze. An automated plunge-freezing device (Vitrobot Mark IV, FEI) was used to perform the blotting and freezing of the grids automatically. Grids were stored in liquid nitrogen until the recording sessions with the electron microscope.

### Cryo-ET data acquisition and processing

Cryo-EM images were acquired using a Krios G4 microscope (Thermo Fisher Scientific) at 300 keV, a K3 direct electron detector (Gatan) in electron-counting mode, and a Quantum-LS Energy Filter (Gatan) with a slit width of 20 eV. Images were recorded at a nominal magnification of ×64,000, which has a physical pixel size of 1.34 Å/pixel. Tilt series were acquired using the SerialEM software (Mastronarde, 2005) with the following settings: target defocus of 2–3 μm, angular range from -36° to 36° with 4° increments, image acquisition with 24 movie frames, and total electron dose of ∼170 electrons/Å^2^. Beam-induced motion in each movie was corrected using the alignframes program in the IMOD software (Kremer et al., 1996; Mastronarde and Held, 2017). Tilt series alignment, contrast transfer function (CTF) correction, and back-projection were performed using IMOD to generate the reconstructed 3D tomograms.

For the initial process of subtomogram averaging, tomograms were 16×binned to reduce computational load. Positions of each DMT were manually tracked using the 3dmod program in IMOD, and initial particle positions were placed at about 48 nm intervals on the DMT. Alignment was performed using the Particle Estimation for Electron Tomography (PEET) software (Nicastro et al., 2006) with volumes of 60×60×60 voxels in the 16×binned tomograms. A previously reported zebrafish DMT structure (EMD-34791; Yamaguchi et al., 2023) was used as the initial reference. Duplicates of aligned subtomogram positions were removed at the end of the alignment process.

Based on the aligned coordinates and rotation angles of the 16×binned subtomograms, local refinement was performed in the unbinned tomograms using the RELION software (Zivanov et al., 2022). First, local refinement was performed with 640×640×640 voxels containing all protofilaments of the B-tubule. Then, further local refinement was performed with 240×240×240 voxels, targeting three distinct regions centered on (i) OADβ, OADγ, IADfα, and IADfβ MTBDs; (ii) IADa MTBD; and (iii) IADd MTBD. 3D classification process in RELION software was used to exclude classes containing debris particles or classes showing B-tubule surface without clear MTBD densities.

Sectional slices and 3D image snapshots of the refined volumes were generated using the 3dmod program in IMOD and isosurface rendering in UCSF ChimeraX software (Pettersen et al., 2021), respectively. MTBDs and putative CTT densities were segmented by masking out tubulin densities from the refined volumes. Tubulin masks were generated using the molmap command in UCSF ChimeraX at a resolution of 8 Å, using the tubulin models obtained from the AlphaFold Protein Structure Database (Jumper et al., 2021; Varadi et al., 2022) and fitted into the refined volumes. The following models were used: α-tubulin, UniProt ID: Q6GQM1, residues 1–437; and β-tubulin, UniProt ID: Q6P5M9, residues 1–426. To visualize the potential contacts between MTBDs and tubulin CTTs, a Gaussian low-pass filter with a cutoff of 10 Å was applied to the refined volumes using EMAN2 software (Tang et al., 2007). Electrostatic potentials on the molecular surfaces of the MTBD models were calculated and visualized using the Coulombic command in UCSF ChimeraX.

### MTBD model preparation

The assignment of zebrafish axonemal dynein heavy chains to individual dynein isotypes was based on previous structural analyses of human respiratory cilia (PDB ID: 8J07; Walton et al., 2023) and bovine sperm flagella (PDB ID: 9FQR; Leung et al., 2025), together with phylogenetic analysis of dynein heavy chains (Kollmar, 2016) and previous gene expression, biochemical, and immunofluorescence analyses in zebrafish (Yamaguchi et al., 2018). Based on these studies, we assigned Dnah9 to OADβ, Dnah8 to OADγ, Dnah10 to IADfα, Dnah2 to IADfβ, Dnah12 to IADa, and Dnah1 to IADd. Structural models of individual MTBDs were generated using the AlphaFold Server (AlphaFold 3; Abramson et al., 2024), with amino acid sequences of the conserved MTBD cores as inputs. The following protein sequences and residues were used: Dnah9, UniProt ID: A0AB13A7H0, residues 3136–3263; Dnah8, A0A8M1RI45, residues 3324–3458; Dnah10, E7FGT8, residues 3289–3410; Dnah2, A0ACD6B7Q1, residues 3171–3291; Dnah12, A0A8M9P5E8, residues 2616–2752; and Dnah1, A0A8M3AXS6, residues 2829–2964. The LC1 model was obtained from the AlphaFold Protein Structure Database (UniProt ID: Q6DHB1). Prepared models were fitted into the refined volumes by rigid-body fitting using the Fit in Map tool in UCSF ChimeraX.

## Data Availability

The subtomogram averages of the six axonemal dynein MTBDs have been deposited in the Electron Microscopy Data Bank (EMDB) under the following accession numbers: OADβ, EMD-85609; OADγ, EMD-85610; IADfα, EMD-85611; IADfβ, EMD-85612; IADa, EMD-85613; and IADd, EMD-85614.

All deposited data will be publicly available upon publication of this article.

## Author Contributions

M. Kikkawa and H. Yamaguchi conceived, designed, and supervised the study. H. Yamaguchi performed all experiments and analyses. H. Yamaguchi and M. Kikkawa wrote the manuscript.

## Funding

This work was supported by the following funding agencies:

Kazato Research Foundation (Kazato Research Encouragement Prize)

Hiroshi Yamaguchi

Japan Society for the Promotion of Science (KAKENHI Grant Number 24K18105)

Hiroshi Yamaguchi

Japan Society for the Promotion of Science (KAKENHI Grant Number 21H04762)

Masahide Kikkawa

Japan Society for the Promotion of Science (KAKENHI Grant Number 21H05248)

Masahide Kikkawa

The funders had no role in study design, data collection and interpretation, or the decision to submit the work for publication.

## Acknowledgement

This research was supported by the Research Support Project for Life Science and Drug Discovery (Basis for Supporting Innovative Drug Discovery and Life Science Research (BINDS)) from AMED under Grant Number JP26ama121002.

The authors used ChatGPT (OpenAI; GPT-5.6, GPT-6, and GPT-6.2) to assist with English translation, language editing, and manuscript organization. The authors reviewed and revised the output and take full responsibility for the final manuscript.

## Abbreviations

cryo-EM: cryo-electron microscopy
cryo-ET: cryo-electron tomography
CTF: contrast transfer function
CTT: C-terminal tail
DMT: doublet microtubule
IAD: inner arm dynein
MTBD: microtubule-binding domain
N-DRC: nexin–dynein regulatory complex
OAD: outer arm dynein
PTM: post-translational modification

---

**Figure S1.**
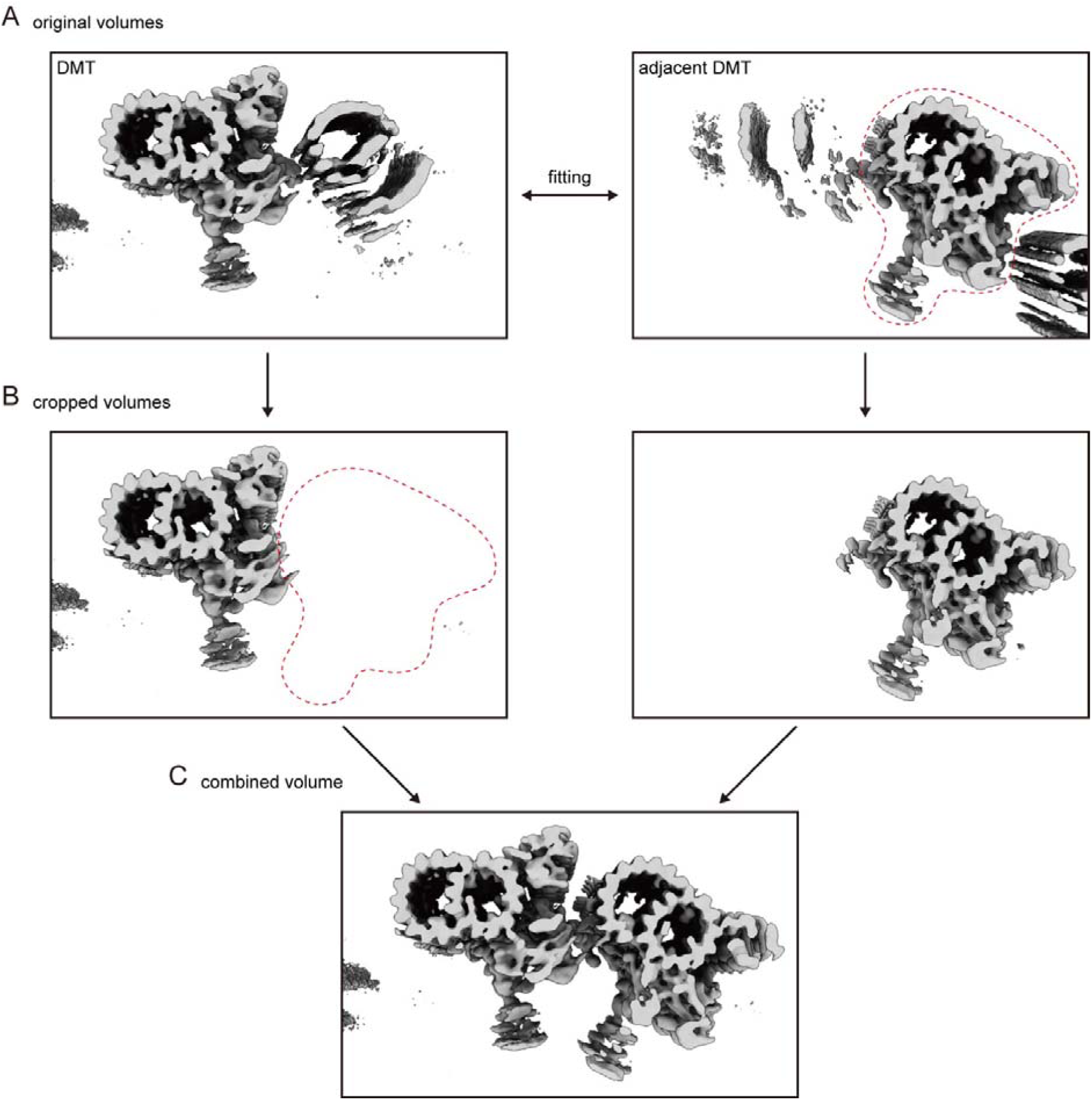
Procedure for generating the combined volume of DMT and adjacent DMT. (A) Local refinements of DMT and adjacent DMT were performed separately, and the resulting volumes were aligned using the Fit in Map tool in UCSF ChimeraX (Pettersen et al., 2021). A region of interest in the adjacent DMT was selected (red dotted outline) and extracted, as shown in B, right. (B) The region in the DMT volume corresponding to the selected region in the adjacent DMT was removed. (C) The extracted volume of the adjacent DMT was integrated with the DMT volume from which the corresponding region had been removed to generate a combined volume of the DMT and its adjacent DMT. EMAN2 software (Tang et al., 2007) was used to extract or integrate these volumes.

**Figure S2.**
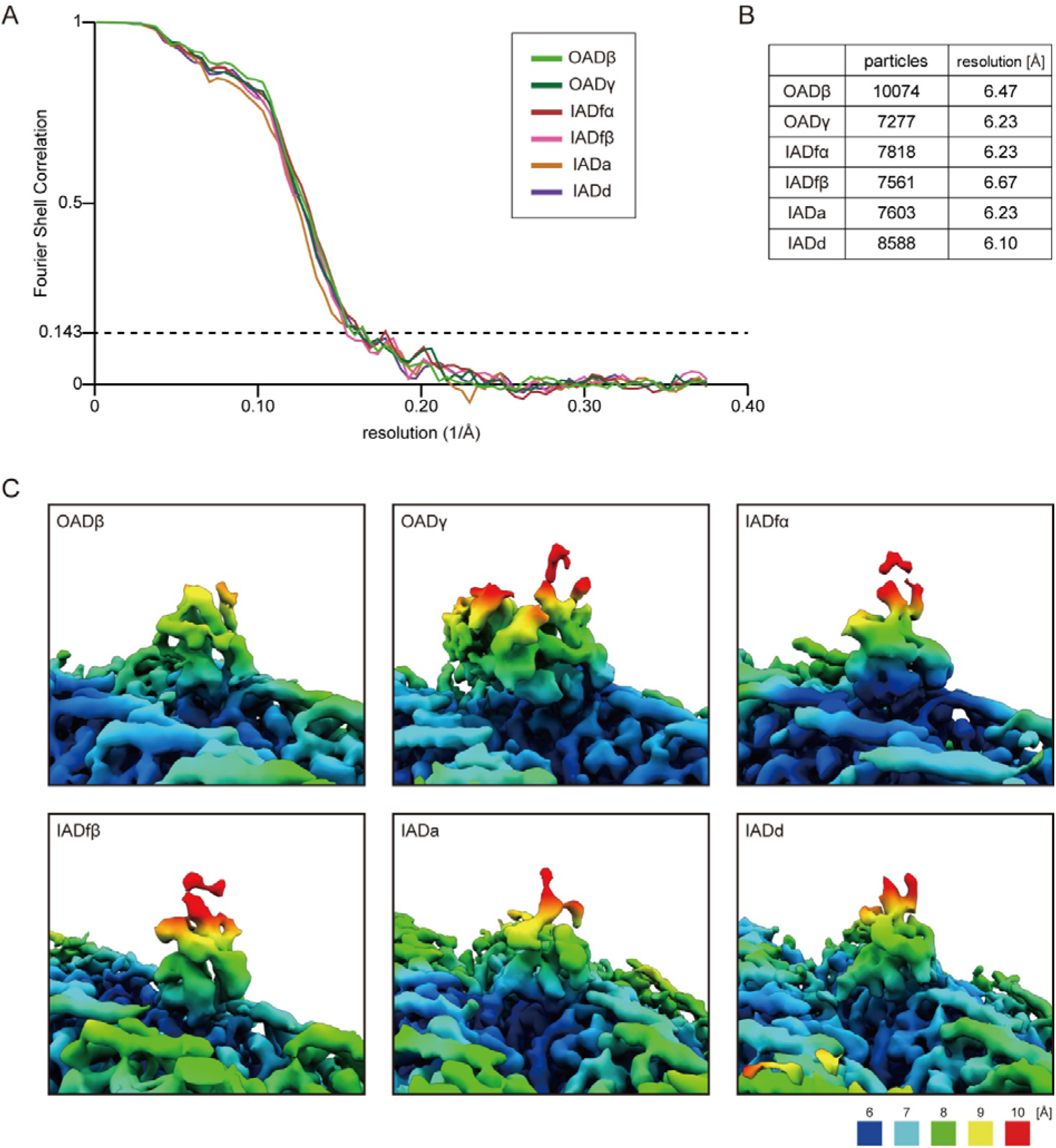
Fourier shell correlation plots and local resolution maps of the MTBD structures. (A) Fourier shell correlation (FSC) plots of each MTBD structure. Final resolutions were determined using the FSC=0.143 cutoff criterion. (B) Particle numbers and final resolutions for each MTBD structure. (C) Local resolution maps of each MTBD structure. Map surfaces are colored according to the local resolution, as indicated by the color scale at the bottom right. The tubulin regions exhibit local resolutions of approximately 6 Å, whereas the MTBD regions exhibit local resolutions of approximately 8–10 Å.

**Figure S3.**
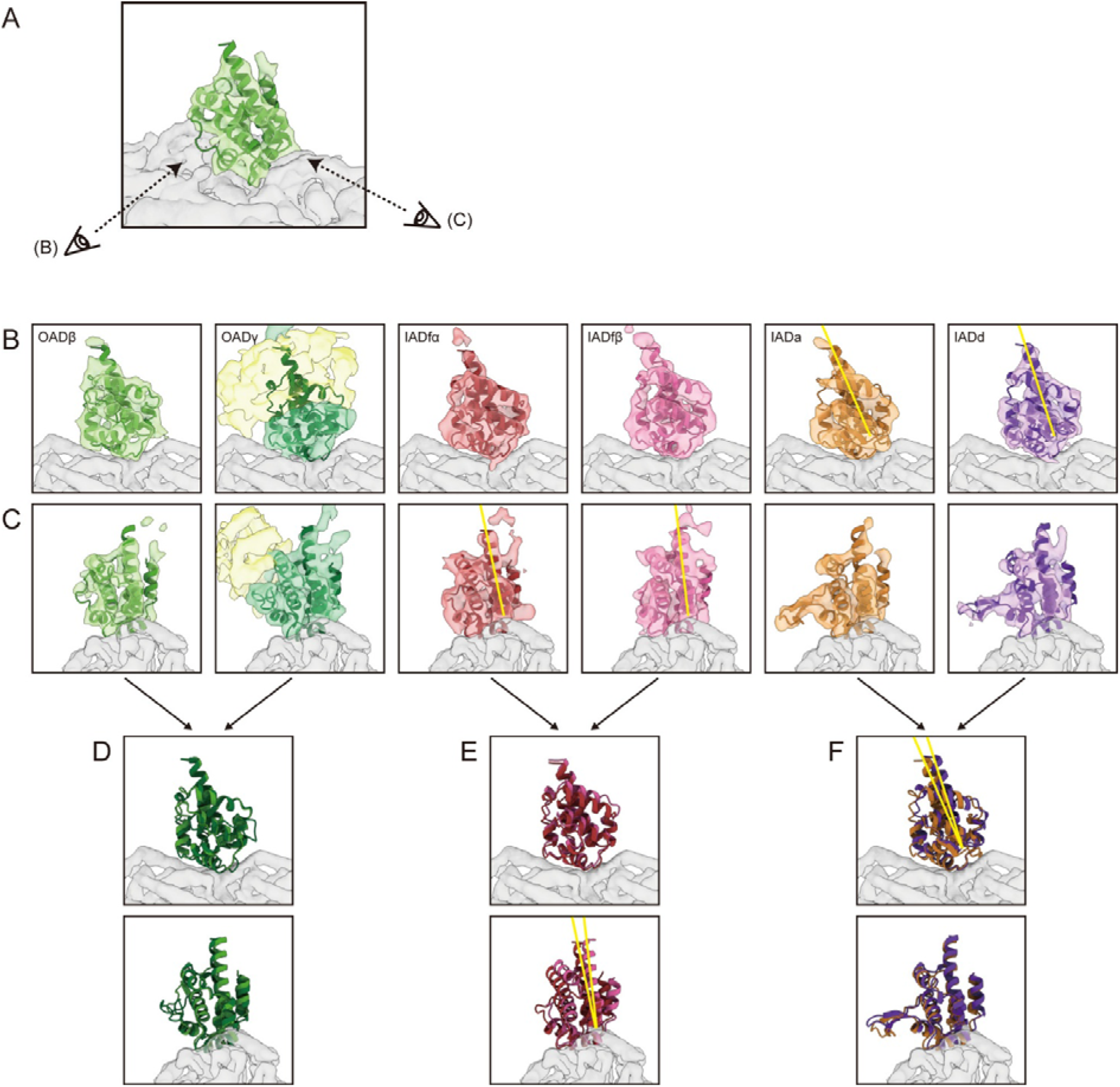
Structural comparison of axonemal dynein MTBDs bound to the native B-tubule surface. (A) Viewing directions of the MTBDs shown in B–C. Direction in B corresponds to the side view of the microtubule; direction in C corresponds to the cross-sectional view of the microtubule. (B–C) Structural comparison of the axonemal dynein MTBDs with the AlphaFold-predicted models shown in Figures 3D–E, 4D–E, and 5D–E overlaid. The structures are aligned by superimposing the tubulin dimers to which the MTBDs are bound. (D) Overlaid models of OADβ and OADγ MTBDs for a detailed comparison. (E) Overlaid models of IADfα and IADfβ MTBDs for a detailed comparison. The CC2 helices of their coiled-coil stalks, highlighted with yellow lines, exhibit different orientations in the microtubule cross-sectional plane. (F) Overlaid models of IADa and IADd MTBDs for a detailed comparison. The CC2 helices of their coiled-coil stalks, highlighted with yellow lines, exhibit different orientations in the microtubule longitudinal plane.

